# Genome editing efficiency in Spatula MVD-vitrified vs. fresh mouse zygotes: comparing microinjection and electroporation delivery

**DOI:** 10.64898/2026.12.02.769680

**Authors:** Geraldine Schlapp, María Noel Meikle, Jorge Luis Pórfido, Alejo Menchaca, Martina Crispo

**Affiliations:** Laboratory Animal Biotechnology Unit, Institut Pasteur de Montevideo, Montevideo, Uruguay; Plataforma de Investigación en Salud Animal, Instituto Nacional de Investigación Agropecuaria (INIA), Montevideo, Uruguay; Fundación IRAUy, Instituto de Reproducción Animal Uruguay, Montevideo, Uruguay

## Abstract

Genetically modified mouse models are typically generated via CRISPR/Cas9 delivery into zygotes either by microinjection or electroporation, and vitrified-warmed zygotes have emerged as a strategy to improve embryo availability and workflow flexibility. However, the combined effect of delivery method and zygote status on reproductive outcomes and editing efficiency has not been systematically evaluated. This study compared microinjection and electroporation for CRISPR/Cas9 delivery in fresh and vitrified-warmed mouse zygotes, using the generation of a specific point mutation in the *Syce1* gene. Zygotes were vitrified-warmed using the Spatula MVD method or used fresh, and assigned to microinjection or electroporation in a factorial design. Embryo survival was lower after microinjection than electroporation regardless of zygote status (59.3–69.1% vs. 96.6–99.0%; P < 0.0001). Cleavage rate showed a significant interaction between factors (P = 0.005), driven by a lower rate in fresh electroporated zygotes (60.6%) compared to the other three groups (73.4–81.0%), an effect not observed after vitrification. Neither pregnancy nor birth rate was significantly affected by either factor. Fresh microinjected zygotes yielded markedly fewer knock-in-positive founders (8.3%) than the other three groups (46.4–62.5%), which did not differ from each other. These results show that Spatula MVD-vitrified zygotes are compatible with CRISPR/Cas9 delivery by either method and that vitrification or electroporation, alone or in combination, was associated with a markedly higher knock-in efficiency than fresh microinjection. Electroporation offers a faster and technically simpler alternative to microinjection for generating point-mutation mouse models and the use of banked vitrified zygotes avoids repeated superovulation schemes, offering a practical strategy for optimizing embryo and resource management in genome editing facilities.

## Introduction

Genetically modified mouse models have been essential for modeling human diseases since the early 1980s, with the development of zygote microinjection representing a key foundational technology [1] . After nearly three decades of advances, the emergence of the CRISPR/Cas9 system has allowed the generation of mouse models that mimic human pathologies with high precision, in a faster, more efficient and cost-effective manner than ever. The contribution of this technology has been fundamental in advancing our understanding of human disease biology and enabling the development and evaluation of diagnostics, therapeutics, and preventive interventions. In its early implementation, the CRISPR/Cas9 system relied on the microinjection of zygotes [2], a widely used but technically demanding and time-consuming technique that requires costly equipment and experienced operators, thereby limiting the capacity of many laboratories to generate genetically modified mice. In recent years, electroporation has emerged as a simpler and high-throughput strategy for delivering CRISPR/Cas9 reagents [3]. Through electroporation, gRNA–Cas9 ribonucleoprotein (RNP) complexes can pass from the surrounding medium to the cytoplasm through temporary cell membrane pores which are created by an electrical pulse in a few milliseconds. Different types of square wave pulse electroporators can be utilized, in which CRISPR/Cas9 mix delivery into the embryos is performed inside the gap of a polycarbonate disposable cuvette [4,5] or using a microscope slide plate with electrodes [6,7] . Electroporation enables the treatment of large groups of embryos (30-50) in a single round, with a high survival rate and high efficiency particularly for NHEJ-mediated indel generation [8,9] and also for HDR-mediated precise genetic modifications using single-stranded oligodeoxynucleotides (ssODN) [4]. Some groups have reported successful generation of floxed mouse models by electroporation of CRISPR-RNP and long single-stranded DNA in mouse zygotes [10] and dsDNA in two-cell embryos [11]. Larger DNA fragments (approximately 1.5 kb), however, still rely on microinjection.

Ensuring a continuous supply of embryos, for both zygote microinjection and electroporation, remains a logistical challenge in CRISPR/Cas-based genome editing workflows. To overcome these constraints, zygote cryopreservation to maintain embryo availability prior to microinjection procedure has been proposed and is increasingly being adopted. Vitrified-warmed zygotes are employed as a ready-to-use source of embryos for CRISPR/Cas-based genome editing, providing greater flexibility than fresh *in vivo*- or *in vitro*-derived embryos. Importantly, mutation rates appear to remain unaffected across species [12–15]. A range of embryo vitrification strategies have been reported, including approaches such as the Spatula MVD method, which utilizes a home-made device and cryoprotectant media that are easily prepared in the laboratory, and has been implemented in different species [16,17]. The spatula device can accommodate up to 40 mouse embryos in a small vitrification drop. Embryos are dehydrated in two cryoprotectant medium drops of increasing osmolarity, then loaded onto the platform and finally submerged into liquid nitrogen (LN_2_). This simple and cost-effective method also occupies less space in LN_2_ dewars compared with conventional cryotubes [18] .

The combined use of both strategies, i.e. electroporation and vitrified zygotes, could facilitate the implementation of CRISPR/Cas9 technology in small genome editing facilities by optimizing human and animal resources. Zygote cryobanking as a source of embryos for CRISPR/Cas9 microinjection has also been reported [19], avoiding the continuous breeding and maintenance of animals. Thus, the incorporation of electroporation into the genome editing pipeline could improve overall efficiency and reduce the time required for producing on-demand mouse models. However, the overall efficiency of genome-edited model production may be influenced by multiple factors across the workflow. Differences in vitrification protocols can affect zygote survival and developmental competence after warming, while electroporation efficiency depends on the type of electroporator and the specific conditions applied. Therefore, systematic evaluation of the combined procedure under defined experimental conditions is essential for this strategy to become a reliable and widely applicable genome editing approach.

The main objective of this study was to compare the use of microinjection and electroporation for the delivery of CRISPR/Cas9 reagents into fresh and Spatula MVD-vitrified zygotes, in a factorial design, in terms of reproductive outcomes and mutation efficiency. To fulfill this objective, CRISPR/Cas9 microinjection or electroporation were performed in both fresh and vitrified-warmed zygotes to produce a specific point mutation in the *Syce1* gene.

## Materials and methods

### Animals and housing

Animals were bred and maintained at the specific pathogen-free (SPF) animal facility of the Laboratory Animal Biotechnology Unit of Institut Pasteur de Montevideo, Uruguay, at 20±1 °C, 30-70% relative humidity and 14/10 light/dark cycle. They were housed in individually ventilated cages (IVC-Tecniplast, Milan, Italy) containing chip bedding (Toplit 6, SAFE, Augy, France), provided with nesting and enrichment material and ad *libitum* autoclaved food (D113, SAFE, Augy, France) and autoclaved filtered water. Animal handling and procedures were performed according to national law 18.611 and international animal care guidelines NRC [20]. Experimental protocol (permit number #005-23) was approved by the Institut Pasteur de Montevideo Animal Care and Use Committee.

### Experimental design

In the present work, both fresh and vitrified-warmed zygotes were either microinjected or electroporated with a CRISPR/Cas9 mix to produce a point mutation mouse model (Fig 1). For each embryo production session, female donors (n=74) were superovulated (Day 0 and 2). Then, zygotes were collected (Day 3) at 0.5 days post coitum (dpc) and were divided into two groups, maintained as fresh (n=924) or to be subjected to vitrification (n=1034). Soon after collection, fresh embryos were subdivided into two groups, to be microinjected (F-MI group; n=506) or electroporated (F-EP; n=418) at Day 3 with CRISPR/Cas9 reagents. Also on Day 3, the remaining zygotes were vitrified and stored in LN_2_ to be warmed and subdivided into two groups, to be microinjected (V-MI group, n=418) or electroporated (V-EP, n=351), in the same conditions used for the fresh embryos. After microinjection or electroporation, all the treated zygotes were incubated at 37 °C, 5% CO_2_ in air, until 2-cell stage when they were transferred to pseudopregnant females. Embryo survival rate (viable/microinjected or viable/electroporated embryos), cleavage rate (two-cell/alive embryos), pregnancy rate (pregnant/transferred females), birth rate (live pups/transferred embryos), indel-positive founders (n/total) and knock-in-positive founders (KI; n/total) were determined. A total of 5 embryo production sessions were performed for each group, which were managed as independent replicates in the statistical model. The efficiency of CRISPR/Cas9 system to produce the point mutation of interest was determined by Sanger sequencing of tail biopsies from live pups. Unless otherwise indicated, chemicals were purchased from Sigma Chemical Company (St. Louis, MO, US).

**Fig 1.**
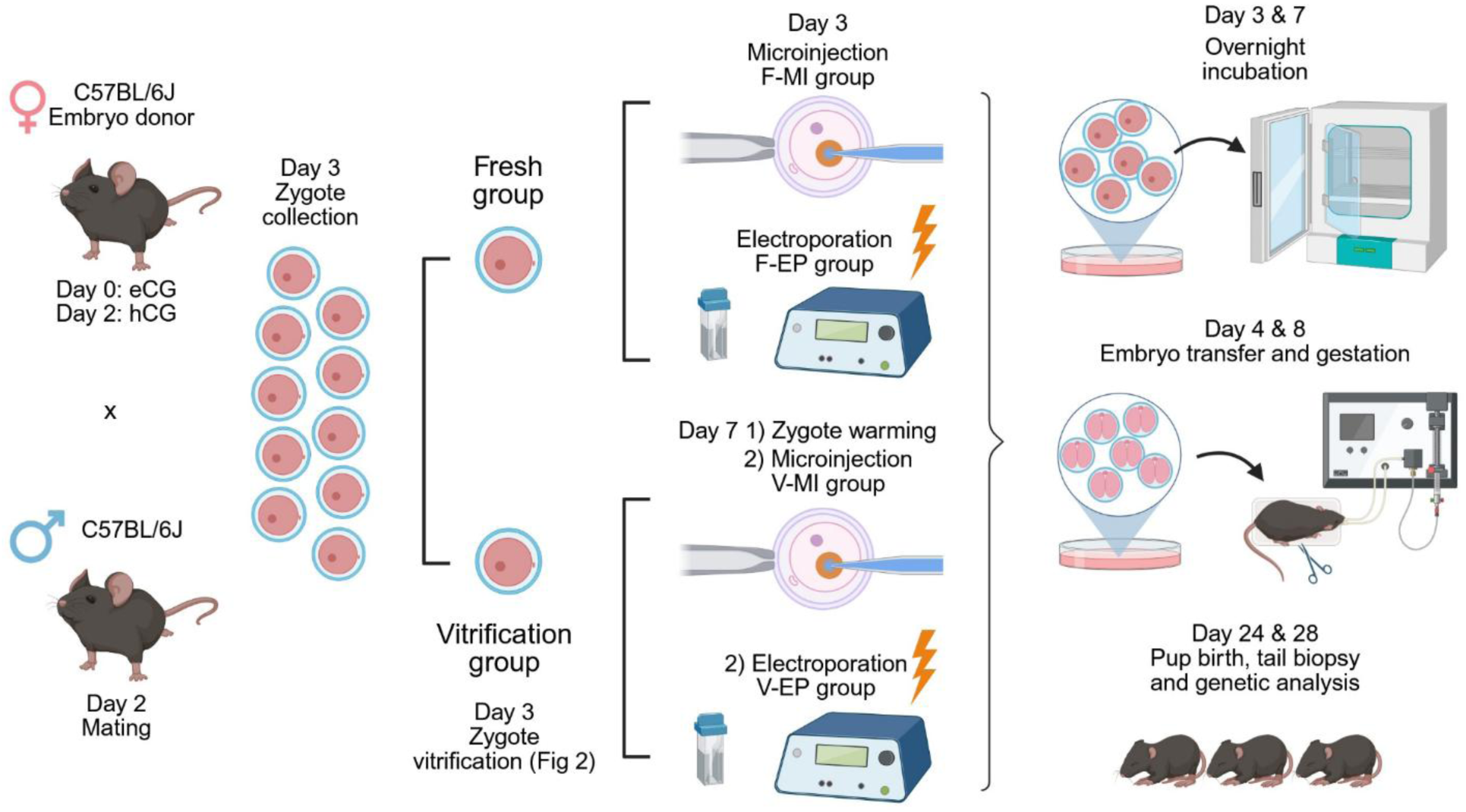
Schematic representation of experimental design. C57BL/6J females were subjected to superovulation (Day 0 and 2) and bred with C57BL/6J reproductive males. Zygotes were collected from the ampulla at 0.5 dpc (Day 3) and allocated to two groups, to be subjected to vitrification on the same day or maintained as fresh zygotes. Fresh zygotes were allocated to two groups to be microinjected (F-MI group) or electroporated (F-EP group) with CRISPR/Cas9 reagents (Day 3). Surviving embryos were incubated overnight and transferred to pseudopregnant females at two-cell stage (Day 4). Vitrified zygotes were warmed few days later (Day 7) and subjected to the same procedures as for fresh ones, to be microinjected (V-MI group) or electroporated (V-EP group) and finally transferred to recipient females the day after. Created in BioRender. Schlapp, G. (2026) https://BioRender.com/peetuit

### Zygote collection

Zygotes were produced in 3–4 week-old C57BL/6J females (n=74). The donors received a single dose of 5 IU of equine chorionic gonadotrophin (eCG; Novormon®, Zoetis, Buenos Aires, Argentina) and, 46 h later, a single dose of 5 IU of human chorionic gonadotrophin (hCG; Chorulon®, Intervet International B.V., Boxmeer, Netherlands), both administered via intraperitoneal (i.p.) injection [21]. Females were immediately mated with adult C57BL/6J male mice (1:1) and then, humanely euthanized by cervical dislocation 22 h after mating. The oviducts were excised and zygotes were collected from the swollen ampulla in M2 medium containing 0.3 mg/mL hyaluronidase to remove cumulus cells. All ova/zygotes were maintained in M16 medium microdrops under embryo tested paraffin oil in 5% CO_2_ in air at 37 °C [22].

### Zygote vitrification/warming

After collection, embryos were evaluated under the stereomicroscope (Olympus SZ61) at 50x for proper morphological appearance. Zygotes were confirmed by the presence of two polar bodies and then randomly assigned to be maintained as fresh (F) or subjected to vitrification (V) using the home-made Spatula MVD method (Fig 2)[18].

**Fig 2.**
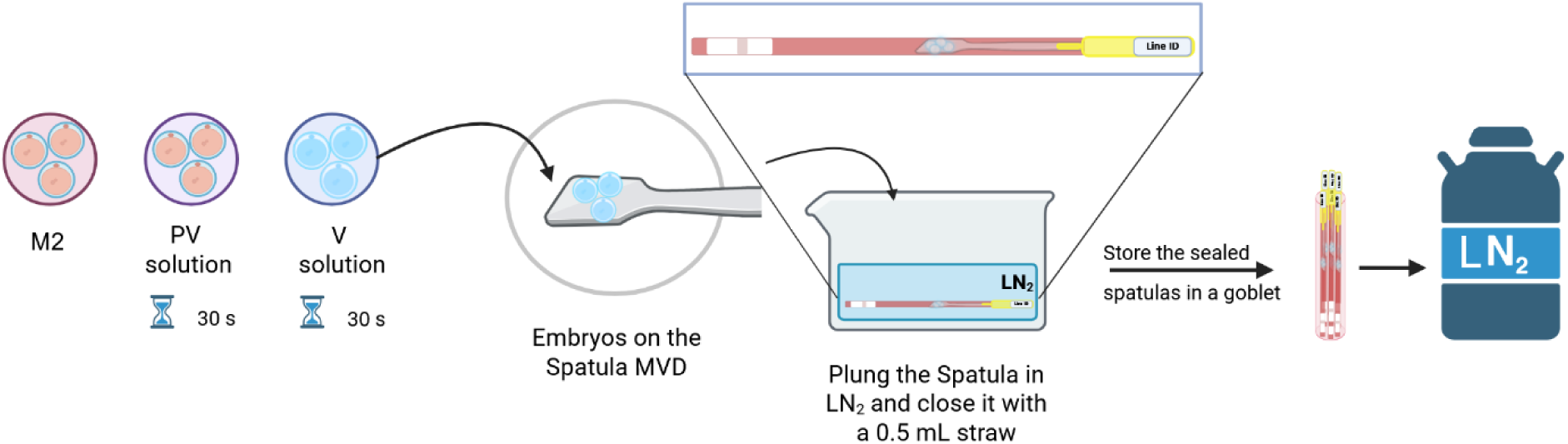
Scheme of the vitrification process using Spatula MVD. Modified and reprinted from Schlapp et al. 2025 under a CC BY license, with permission from Journal of Visualized Experiments editorial, original copyright 2025. Created in BioRender. Schlapp, G. (2026) https://BioRender.com/ril439l Vitrification was performed as described in Schlapp et al, 2024 [19]. Briefly, zygotes were placed in a pre-vitrification solution (10% dimethyl sulfoxide (Me_2_SO), 10% ethylene glycol, and 80% M2 medium), for 30 s and immediately transferred to a vitrification solution (15% Me_2_SO, 15% ethylene glycol, 10% M2 and 60% Ficoll) for another 30 s, under the stereomicroscope. Using a glass pipette, zygotes were loaded on the spatula, which was immediately plunged into LN_2_ and 5 s later sealed with a 0.5 mL straw. Spatulas were stored in a LN_2_ dewar until microinjection or electroporation. Warming was performed by dipping the spatulas in a 500 µL M2 drop containing 0.5 M sucrose, allowing the zygotes to fall from the spatula. Embryos were immediately washed in 0.5 M and 0.25 M sucrose drops for 2 min each and rinsed in M2 several times. After warming, zygotes were maintained in M16 drops at 37 °C and 5% CO_2_ for one hour and then subjected to microinjection or electroporation.

### CRISPR/Cas9 microinjection and electroporation

To evaluate the overall efficiency of CRISPR/Cas9 microinjection or electroporation in fresh or vitrified-warmed zygotes we performed a point mutation at c.203-2A>G in the *Syce1* murine gene, which is equivalent to a *SYCE1* human gene mutation with the aim of producing a humanized mouse model of infertility. The allele design (S1 Fig) and mix reagents were previously used in our facility to produce the expected mouse gene edited line by electroporation into fresh zygotes [23]. Guide sequence and ssODN sequence are listed in S2 Table.

The day of microinjection or electroporation, an initial CRISPR/Cas9 mix was prepared and further diluted 1:20 with MI buffer (1 mM Tris, 0.1 mM EDTA, pH 8) to obtain the mix for microinjection (final concentration 13 ng/μl sgRNA, 65 ng/μl Cas9 protein, and 40 ng/μl ssODN) and 1:2 with optiMEM medium (Thermo Fisher Scientific, Waltham, MA, USA) to obtain the mix for electroporation (final concentration 130 ng/μl sgRNA, 650 ng/μl Cas9 protein, and 400 ng/μl ssODN). Mixes were maintained in ice until use.

Cytoplasmic microinjection of RNP complexes was performed as described previously [19] using an automatic injector (FemtoJet® 4i, Eppendorf, Hamburg, Germany), an inverted microscope (TE 2000, Nikon, NY, US) mechanical micromanipulators (Transferman® 4r, Eppendorf) and home-pulled injection pipettes (O.D. 1.0 mm, I.D. 0.78 mm, 10 cm length; Sutter Instrument, Novato, CA, US). Electroporation procedure was similar to the previously employed in our laboratory [23]. Groups of 30-35 zygotes were previously washed in one drop of M2 medium, then in a drop of Opti-Mem medium and transferred to a 20 μl drop of CRISPR/Cas9 mix. The entire solution was transferred to a pre-warmed 1-mm disposable cuvette (Thermo Fisher Scientific, Waltham, MA, USA) using a P20 pipette and placed in an ECM830 electroporator (BTX, Holliston, MA, USA). Two pulses of 30 V, 3 ms duration with a 100 ms interval, were applied. Immediately after electroporation, embryos were retrieved from the cuvette placing 100 μl of M2 medium inside, aspirating all the solution using a plastic Pasteur pipette and discharging the media in a plastic Petri dish. Two or three washes of the cuvette were done to retrieve all the zygotes. After each microinjection or electroporation series, zygotes were transferred to a M2 drop to evaluate viability under a stereomicroscope (50x). Surviving embryos were maintained in M16 drops at 37 °C and 5% CO_2_ until 1.5 dpc (two cell-stage) to be transferred to female recipients. Surviving zygotes were defined according to standard criteria [24] .

### Embryo transfer

A total of 36 B6D2F1 recipient females were transferred with an average of 20 two-cell embryos each the day after microinjection or electroporation. Number of recipient females per group was as follows: F-MI: n=10, F-EP: n=10, V-MI: n=7 and V-EP: n=9. To induce pseudopregnancy, adult B6D2F1 females were mated with in-house vasectomized adult males with proven sterility and checked for copulatory plugs the day of embryo transfer (0.5 dpc). Recipient females were deeply anesthetized with a mixture of ketamine-xylazine (ketamine 110 mg/kg, Pharmaservice, Ripoll Vet, Montevideo, Uruguay; xylazine 13 mg/kg, Seton 2%; Calier, Montevideo, Uruguay) via i.p. injection. Soon after anesthesia, each female received one dose of tolfenamic acid s.c. (1.0 mg/kg, Tolfedine®, Vetoquinol, Lure, France) to provide surgical analgesia [25]. Females were placed over a warm pad to avoid hypothermia, both during surgery and recovery. In average, a total of twenty embryos were transferred to each recipient female through the infundibulum into both oviducts, using a pulled glass pipette and M2 medium [26]. Animals were monitored until full recovery from anesthesia and inspected the day after the surgery. Pregnancy diagnosis was determined by visual inspection by an experienced animal caretaker two weeks after embryo transfer and litter size was recorded on day 21 after birth.

### Genotyping of pups

A total of 80 F0 pups were subjected to PCR. Ear marking and tail biopsies were taken at weaning and digested overnight at 55 °C using 0.5 mg/mL proteinase K (Life Technologies, Austin, TX, US) in lysis buffer (10 mM Tris pH 8; 100 mM NaCl; 10 mM EDTA pH 8; and 0.5% SDS). On the following day, a 5 M NaCl solution was added to the digestion mix (Cf = 1,875M), ice-incubated for 10 min and then centrifuged at 9500 g for 10 min. Supernatant containing DNA was precipitated with cold 95% ethanol. DNA was pelleted and washed with cold 70% ethanol. Pellet was completely dried at 50 °C and then resuspended in ddH_2_0. PCR with specific primers spanning the editing point in *Syce1* gene was performed in a Thermal cycler 2720 (Applied Biosystems), using Q5® High-Fidelity DNA Polymerase (New England BioLabs, Ipswich, MA, US). PCR products were checked in GreenSafe Premium (NZYTech, Lisboa, Portugal) stained 1% agarose gel electrophoresis. PCR products from all pups were purified and Sanger-sequenced by Macrogen, Inc. using custom primers (PCR and sequencing primers are listed in S2 Table). Control amplicons from wild-type C57BL/6J animals were generated and sequenced with the same primer. Chromatograms were analyzed with the ICE (Inference of CRISPR Edits) Analysis Tool (EditCo Bio, formerly Synthego; https://ice.editco.bio), which deconvolutes edited and control Sanger traces to estimate overall editing efficiency and the profile and relative abundance of each edit type present in the sample [27]. The gRNA and donor sequences used as inputs are given in S2 Table. Two metrics were recorded: the indel score, i.e. the percentage of sequences differing from the wild-type control by insertions or deletions, which was used as a proxy for the cleavage efficiency of the RNP complex under the conditions assayed; and the KI score, i.e. the percentage of sequences carrying the intended knock-in. The two metrics are nested rather than independent: the knock-in score is a subset of the indel score, and a founder positive for knock-in is also positive for indel. Following the EditCo protocol, scores were considered valid only when the model fit (R²) was ≥ 0.8. A model fit below this threshold indicates a chromatogram that could not be resolved by Sanger deconvolution, rather than an absence of editing. For the statistical analysis these animals were classified as non-positive.

Since the generation of the F0 animals was solely for editing efficiency analysis, no breeding was performed with them and therefore no information on the transmission of the mutation to F1 generations is available.

### Statistical analysis

Embryo survival, cleavage, pregnancy, birth rates and the proportions of indel and KI-positive founders were compared among groups by logistic regression in generalized linear mixed models (GLMM), using Navure statistical software [28]. A total of 20 microinjection or electroporation sessions were performed, 5 for each experimental group. Each replicate consisted of one session of each of the four experimental groups carried out in the same round, and five replicates were performed. Data were analyzed using a 2 × 2 factorial design, with zygote status (fresh vs. vitrified) and CRISPR/Cas9 delivery method (microinjection vs. electroporation) as main factors. The statistical model included the zygote status and method as fixed effects. Replicate was included as a random effect for all variables; individual embryo was additionally included for embryo survival and cleavage rate, and recipient female for pregnancy and birth rates. For indel and knock-in classification, replicate was the only random effect. The complete Type III output for all response variables is given in S4 Table.

When a significant interaction between main factors was detected (P < 0.10), the model was refitted with the four experimental groups as a single factor and means were compared by the Tukey method (P < 0.05); these simple-effect comparisons are given in S5 Table. The P < 0.10 criterion was applied to the interaction term alone, with P < 0.05 retained for all other inferences, because tests of interaction have substantially lower power than tests of main effects: in a 2 × 2 design, detecting an interaction of a given magnitude requires on the order of four times the sample size needed for the corresponding main effect [29]. Before each experiment, minimum sample size was estimated to achieve a statistical power of at least 0.80 for all evaluated variables. For indel and KI analyses, a sample was considered positive when the corresponding score was ≥ 1 and the model fit (R²) value was ≥ 0.8. samples not meeting the model-fit criterion were classified as non-positive.

## Results

CRISPR/Cas9 microinjection or electroporation were performed in both fresh and vitrified-warmed zygotes to produce a specific point mutation in *Syce1* gene. For those zygotes subjected to vitrification-warming (n=1,034), recovery rate from the spatula device was 93% (962/1,034) and embryo survival rate post warming was 80% (769/962). The overall results in terms of embryo survival, cleavage, pregnancy, birth rates and for the proportions of indel- and knock-in-positive founders, are summarized in Table 1. For variables in which a significant interaction between the two main factors (zygote status and CRISPR/Cas9 delivery method) was detected, the four experimental groups were compared directly, and the resulting differences are indicated by superscripts in Table 1 (S5 Table). In contrast, if no significant interaction between the main terms was found, only main effects were interpreted, and the group values are shown without pairwise comparisons.

**Table 1.** Embryo survival, cleavage, pregnancy, birth rates, indel-positive and KI-positive founders of CRISPR/Cas9 microinjected or electroporated, fresh or vitrified/warmed C57BL/6J zygotes.

| Group | No. zygotes | Embryo survival rate (viable/treated zygotes) | Cleavage rate (2-cell/viable zygotes) | Pregnancy rate (pregnant/ transferred females) | Birth rate (alive pups*/ transferred embryos) | Indel-positive founders (n/total) | KI-positive founders (n/total) |
|---|---|---|---|---|---|---|---|
| F-MI | 506 | 59.3%<br>(300/506) | 81.0% <sup>a</sup><br>(243/300) | 70.0%<br>(7/10) | 11.3%<br>(24/213) | 25.0%<br>(6/24) | 8.3% <sup>b</sup><br>(2/24) |
| F-EP | 418 | 99.0%<br>(414/418) | 60.6% <sup>b</sup><br>(251/414) | 70.0%<br>(7/10) | 12.9%<br>(28/217) | 60.7%<br>(17/28) | 46.4% <sup>a</sup><br>(13/28) |
| V-MI | 418 | 69.1%<br>(289/418) | 77.8% <sup>a</sup><br>(225/289) | 28.6%<br>(2/7) | 8.10%<br>(12/147) | 75.0%<br>(9/12) | 58.3% <sup>a</sup><br>(7/12) |
| V-EP | 351 | 96.6%<br>(339/351) | 73.4% <sup>a</sup><br>(249/339) | 55.5%<br>(5/9) | 8.10%<br>(16/196) | 81.3%<br>(13/16) | 62.5% <sup>a</sup><br>(10/16) |

Embryo survival, cleavage, pregnancy, birth rates, and indel-positive and KI-positive founders for each experimental group. F: fresh; V: vitrified; MI: microinjection; EP: electroporation. A founder was classified as positive when the corresponding ICE score was ≥ 1% and the model fit (R²) was ≥ 0.8; the indel score includes all sequences differing from the wild type, so every KI-positive founder is also indel-positive and the two columns are nested rather than mutually exclusive. Seventeen founders with R² < 0.8 could not be resolved by Sanger deconvolution; they were included as non-positive and are included in the denominators (per-animal values in S3 Table). Different superscripts within a column indicate differences among experimental groups (P < 0.05, Tukey), shown only for variables with a significant interaction between zygote status and delivery method (P < 0.10); elsewhere only main effects were interpreted and no superscripts are shown. Full analyses are given in S4 Table. *Alive pups 7 days after birth. Indel and KI analysis was performed with the ICE (Inference of CRISPR Edits) Analysis Tool (EditCo Bio).

Regarding the effect of main factors, the results were as follows. Embryo survival rate was not affected by zygote status (fresh vs. vitrified; P = 0.62) but was lower in microinjected than in electroporated zygotes (59.3–69.1% vs. 96.6–99.0%; P < 0.0001). No significant interaction between zygote status and CRISPR/Cas9 delivery method was detected for this variable (P = 0.18).

Cleavage rate was not affected by zygote status (P = 0.31), but it was affected by delivery method, being lower in electroporated than in microinjected zygotes (P = 0.0003). A significant interaction between the two main factors was also found (P = 0.005). Individual group comparisons (Table 1) showed that this interaction was driven by the F-EP group, which had a lower cleavage rate (60.6%) than the other three groups (73.4–81.0%; P < 0.05), while V-EP did not differ from either microinjected group. This indicates that the negative effect of electroporation on cleavage was specific to fresh zygotes and was not observed after vitrification. Pregnancy rate was not significantly affected by zygote status (fresh vs. vitrified; P = 0.11), or delivery method (P = 0.44), and no interaction between main factors was found (P = 0.44). Birth rate was not affected by zygote status (P = 0.13), delivery method (P = 0.68), or their interaction (P = 0.66). The proportion of indel-positive founders was affected by zygote status (P = 0.02) with higher rates in vitrified–warmed zygotes, and showed a trend in the same direction for delivery method, with higher rates after electroporation (P = 0.08). The interaction between the two factors was not significant (P = 0.76), no departure from additivity was detected. The proportion of KI-positive founders was affected by both zygote status (P = 0.004) and delivery method (P = 0.04), and a significant interaction between the two factors was also detected (P = 0.07; interaction terms evaluated at P < 0.10, see Statistical analysis). Individual group comparisons (Table 1) revealed that this interaction was explained by the F-MI group, which had a markedly lower proportion of KI-positive founders (8.3%) than the other three groups (46.4–62.5%; P < 0.05), which did not differ significantly from one another. These results suggest that the combination of fresh zygotes with microinjection specifically compromised knock-in efficiency, whereas any single change — either vitrification or electroporation — was associated with a markedly higher proportion of knock-in-positive founders. The indel and KI scores for each sequenced sample are listed in S3 Table. Seventeen founders returned model fits below the validity threshold (R² < 0.8) and could not be scored reliably by Sanger deconvolution; these were classified as non-positive and are included in the denominators of Table 1. Among indel-positive founders with a valid model fit, indel scores ranged from 2% to 100% (median 67%, n = 45), and among those positive for the knock-in, knock-in scores ranged from 2% to 100% (median 31%, n = 32), reflecting the mosaic composition expected in F0 animals. A representative sequencing analysis of three edited founders and a wild-type control is shown in Fig 3.

**Fig 3.**
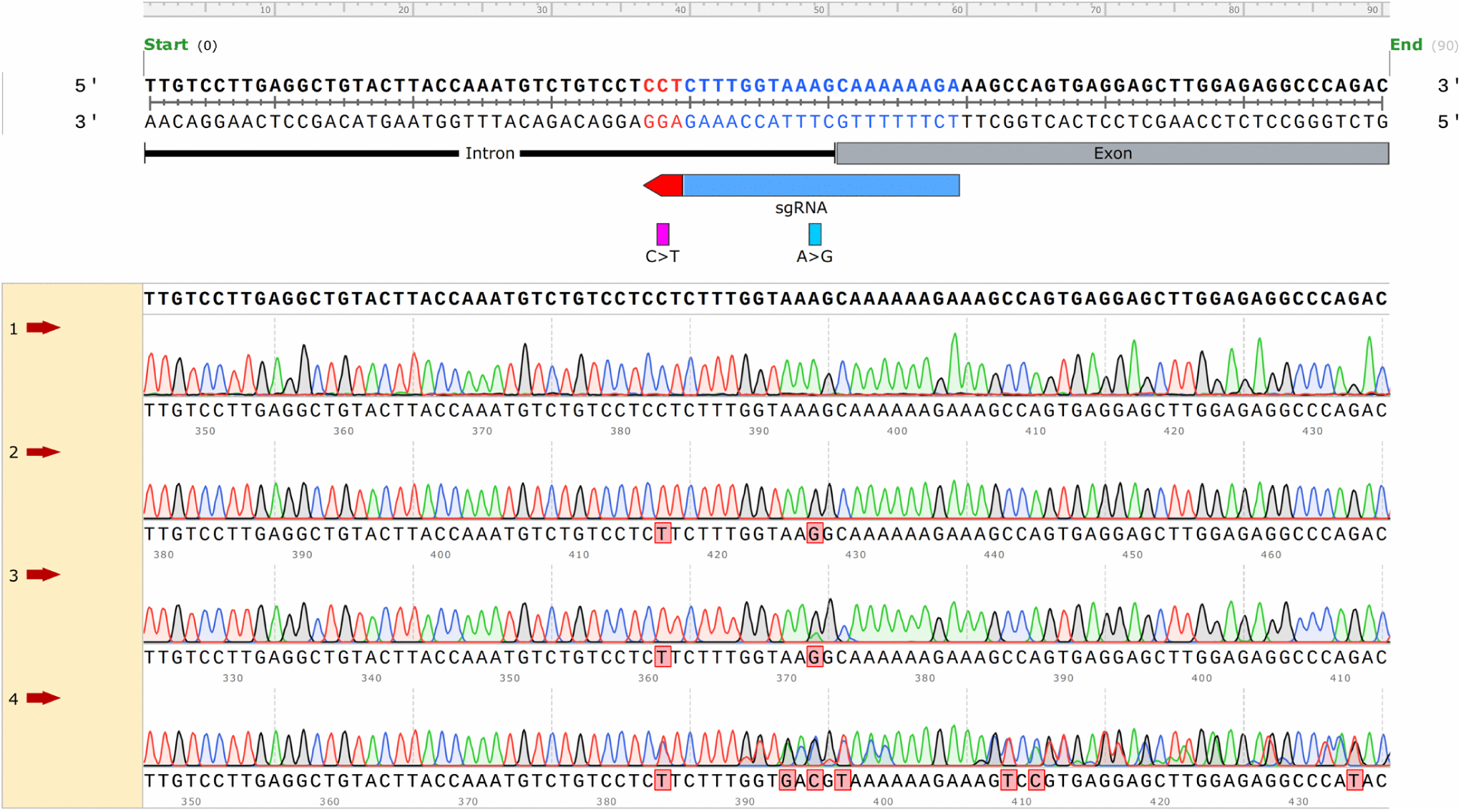
Examples of modifications detected on DNA samples of F0 animals after PCR and Sanger sequencing. Sequences were analyzed with ICE CRISPR Analysis Tool and visual inspection. The chosen sgRNA is highlighted in blue (spacer sequence) and red (PAM sequence). The colored boxes indicate the position and desired changes for PAM mutation (pink) and experimental mutation (light blue). The wild-type reference sequence is shown above the chromatograms. Line 1 corresponds to a wild-type, non-edited mouse. Line 2 corresponds to a founder in which apparently every cell is homozygous for both intended changes (indel and knock-in scores of 100%; pup #36, V-EP group). Line 3 corresponds to a mosaic founder that carries, at least, an allele with both desired mutations and another one carrying only the PAM mutation, as indicated by the superimposed peaks at the A>G position (pup #45, V-MI group). Line 4 shows a mosaic animal which carries multiple alleles. One of them could carry the desired mutations and others are the result of indels generated by NHEJ (pup #53, F-EP group). Image was generated using SnapGene software (from Dotmatics; available at snapgene.com).

## Discussion

The purpose of this study was to compare the use of microinjection and electroporation to produce a CRISPR/Cas9 gene-edited mouse model using spatula vitrified zygotes. A point mutation in *Syce1* murine gene was obtained in approximately 60% of live-born pups derived from vitrified–warmed zygotes with both delivery methods.

Different reproductive outcomes and mutation efficiency were evaluated and statistically analyzed in terms of the effect of the main factors - zygote status (fresh vs. vitrified) and CRISPR/Cas9 delivery method (microinjection vs. electroporation) - and their interaction. Only cleavage rate and the proportion of knock-in-positive founders were affected by the interaction of the main factors, which is discussed below.

In this work, embryo survival was lower in zygotes subjected to microinjection than in those subjected to electroporation (P < 0.0001), which could be explained by the physical injury caused by the pipette injection. However, zygote status (fresh vs. vitrified) did not affect embryo survival. A similar result was previously obtained in B6D2/F1 and C57BL6/J zygotes, in which vitrification did not affect embryo survival to microinjection [19]. Cleavage rate was not affected by the zygote status either, but it was affected by delivery method since electroporation led to a lower cleavage rate overall, and a significant interaction between zygote status and method was found. In this case, the fresh electroporated group showed the lowest cleavage rate (60.6%), in line with the mean cleavage rate (65%) obtained for fresh-zygote electroporation across several KO and point-mutation projects performed in our facility. Several mouse protocols have reported the opposite trend: significantly reduced physical damage and improved embryo development compared to pronuclear microinjection [5,8]. The lower cleavage rate we observed cannot readily be attributed to the pulse conditions, which were those of an optimized published protocol [5]. Interestingly, this detrimental effect of electroporation was not observed in vitrified zygotes in our study. One possible explanation is that after the vitrification–warming process, zygotes with weaker membrane integrity or lower resistance to osmotic stress fail to survive, leaving a subpopulation of surviving zygotes that is more robust to the additional stress imposed by electroporation. This would be consistent with the absence of an additive detrimental effect of electroporation in the vitrified group, in contrast to the fresh group, which includes the full range of zygote quality.

Pregnancy rates in the fresh groups were similar to the rates we usually have in our facility (∼70%) [19]. Neither pregnancy nor birth rate was significantly affected by zygote status, delivery method, or their interaction (pregnancy: P = 0.11, 0.44 and 0.44; birth: P = 0.13, 0.68 and 0.66). Pregnancy rate was nonetheless numerically lower in vitrified zygotes, and the interval between warming and manipulation may be relevant here. Lower pregnancy and birth rates in vitrified/warmed zygotes subjected to microinjection [30] or electroporation [12] have been observed in short culture times (2 h) after warming, which improved when the incubation time was longer (∼ 5 h). In our experiment, the incubation time from warming to microinjection or electroporation was 1 hour. In the former study [30], short culture times were associated with lower numbers of pups born but with higher ssODN-mediated knock-in efficiency, the two outcomes responding to this interval in opposite directions. Our results are compatible with that pattern, although the difference in pregnancy rate was not significant. The fact that the numerically lower pregnancy rate was not reflected in a lower birth rate suggests that pregnancies, once established, progressed to birth at comparable rates across groups. Some negative effects have been reported on embryo vitrification, such as impaired blastocyst development in vitrified-warmed mouse and porcine zygotes [13,19,31], along with increased accumulation of reactive oxygen species, which may lead to mitochondria-dependent apoptosis, DNA damage and epigenetic modifications, in vitrified-warmed eight-cell embryos [32]. Conversely, a study reported a higher implantation rate for vitrified mouse blastocysts compared to fresh ones, using a human vitrification protocol [33]. Blastocyst development, birth, and pup outcomes remain highly influenced by the embryonic stage at which vitrification takes place and by the method used.

In the present work, the highest proportion of knock-in-positive founders was obtained by electroporation of vitrified-warmed zygotes (62.5%, 10 of 16 pups), although this did not differ statistically from the vitrified-microinjected (58.3%) or fresh-electroporated (46.4%) groups. Similar results (80% mutant pups) were obtained by Nakagawa et al. [12] when generating a single amino-acid substitution mouse model by electroporation of vitrified-warmed zygotes, although in that study embryos were produced by IVF and a different vitrification protocol was used. Only the fresh microinjected group showed significantly lower proportion of knock-in-positive founders (8.3 %). A comparable pattern was seen for the proportion of indel-positive founders, which was higher in vitrified zygotes, with a trend in the same direction for electroporation, although no significant interaction between factors was found for this variable. As a main effect, electroporation yielded a higher proportion of knock-in-positive founders than microinjection under our conditions, while also being faster and less technically demanding. The basis of the interaction observed for knock-in-positive founders is unclear. Electroporation induces DNA damage in mammalian cells in its own right [34], and vitrification–warming increases reactive oxygen species, apoptosis and DNA damage markers in mouse embryos [32] and induces stress response genes [35], although both reports examined 8-cell embryos rather than zygotes. We therefore hypothesise that a sublethal insult could leave the zygote more competent for HDR, favouring use of the exogenous ssODN over end joining. Fresh microinjection is the only one of our four conditions in which zygotes received no treatment of this kind. Thus, either vitrification or electroporation alone appears sufficient to enhance knock-in efficiency, although the two approaches may act through distinct mechanisms.

Microinjection is, in mechanical terms, the more invasive procedure, reducing embryo survival to 59.3–69.1% in our hands against 96.6–99.0% after electroporation, yet it gave the lowest knock-in efficiency. Mechanical injury to the membrane and cytoplasm is not equivalent to the oxidative and DNA damage response elicited by the other two treatments; what matters here may therefore be the type of stress rather than its magnitude. A thermal stimulus can have a comparable effect: it has been reported that keeping mouse zygotes at 30 °C for 6 h after CRISPR/Cas9 electroporation increases ssODN-mediated HDR approximately 1.9-fold while leaving overall editing unchanged [36]. The cooling applied there is mild, a few degrees below standard embryo culture temperature and far from the thermal transition involved in vitrification, yet it was sufficient to shift repair towards HDR. The pattern reported in that work, with knock-in affected and indel formation unchanged, is the one we observed. Measuring DNA damage markers at the time of delivery would be the most direct way to test this.

It is important to note that both the electroporation device and the electroporation conditions can influence the results. Cuvette electroporators, which are used to deliver different kinds of molecules into a diverse range of cell types and are common laboratory equipment, have proven effective for generating KO and subtle KI modifications in mouse [5,8] and sheep models [15]. However, more sophisticated electroporators have been developed in which two types of square-wave pulses are applied: the poring pulse, for forming pores in the zona pellucida and cell plasma membrane, and the transfer pulse, for delivering CRISPR/Cas9 reagents into the cytoplasm [3], which could theoretically allow finer control of the whole process. With this type of electroporator, embryos are placed in a 5 mm gap of a Petri dish connected to electrodes, allowing treatment of more than 100 zygotes at a time. Moreover, this type of electroporator enables intraoviductal *in vivo* electroporation of RNPs in recipient females, known as *i*-GONAD [37]. The choice of one device or another depends on the resources available in each laboratory or facility. Our findings therefore apply to the conditions tested and should not be generalized to electroporation as a delivery method. In conclusion, our results encourage the use of electroporation as the delivery technique in combination with vitrified-warmed zygotes to produce point-mutation mouse models, similar to reports by other authors using alternative vitrification protocols [12]. Whether the same advantage extends to other types of edits, such as knock-outs or knock-ins with larger donor templates, remains to be tested. Electroporation offers a simpler and faster alternative to microinjection; it requires less specialized technical expertise and enables the simultaneous treatment of embryo groups. Moreover, the use of vitrified zygotes facilitates scheduling by eliminating the need to superovulate for each session, thereby avoiding the continuous breeding of donor females and the maintenance of stud males.

## Supporting information

S1 Fig. Mouse genome edition strategy

S2 Table. Target gene information and primer sequences

S3 Table. Per-founder indel and knock-in scores obtained with the ICE (Inference of CRISPR Edits) Analysis Tool (EditCo Bio)

S4 Table. Type III analysis of variance for all response variables

S5 Table. Simple effects: comparison of the four experimental groups for the variables showing a significant interaction

## Acknowledgments

We thank Jesús Parada, Ismael González and Gabriel Fernández (Laboratory Animal Biotechnology Unit) who helped with animal handling.

## Supporting information

**S1 Fig. Mouse genome edition strategy.** A) Graphical representation of human SYCE1 transcript and its homologous Syce1 from mouse. Exons are represented by purple boxes and introns by dashed lines. Mouse Syce1 c.203-2A>G is equivalent to Human SYCE1 c.197-2A>G mutation (highlighted in light blue). B) Alignment and comparison of mouse and human genomic sequences in the region of interest. Created in BioRender (https://BioRender.com).

**S2 Table. Target gene information and primer sequences**

**S3 Table. Per-founder indel and knock-in scores obtained with the ICE (Inference of CRISPR Edits) Analysis Tool (EditCo Bio), and the resulting classification of each founder.**

**S4 Table. Type III analysis of variance for all response variables**

**S5 Table. Simple effects: comparison of the four experimental groups for the variables showing a significant interaction.**

