## Supplementary figures and images for "Genome editing efficiency in Spatula MVD-vitrified vs. fresh mouse zygotes: comparing microinjection and electroporation delivery"

### S1 Fig. Mouse genome edition strategy

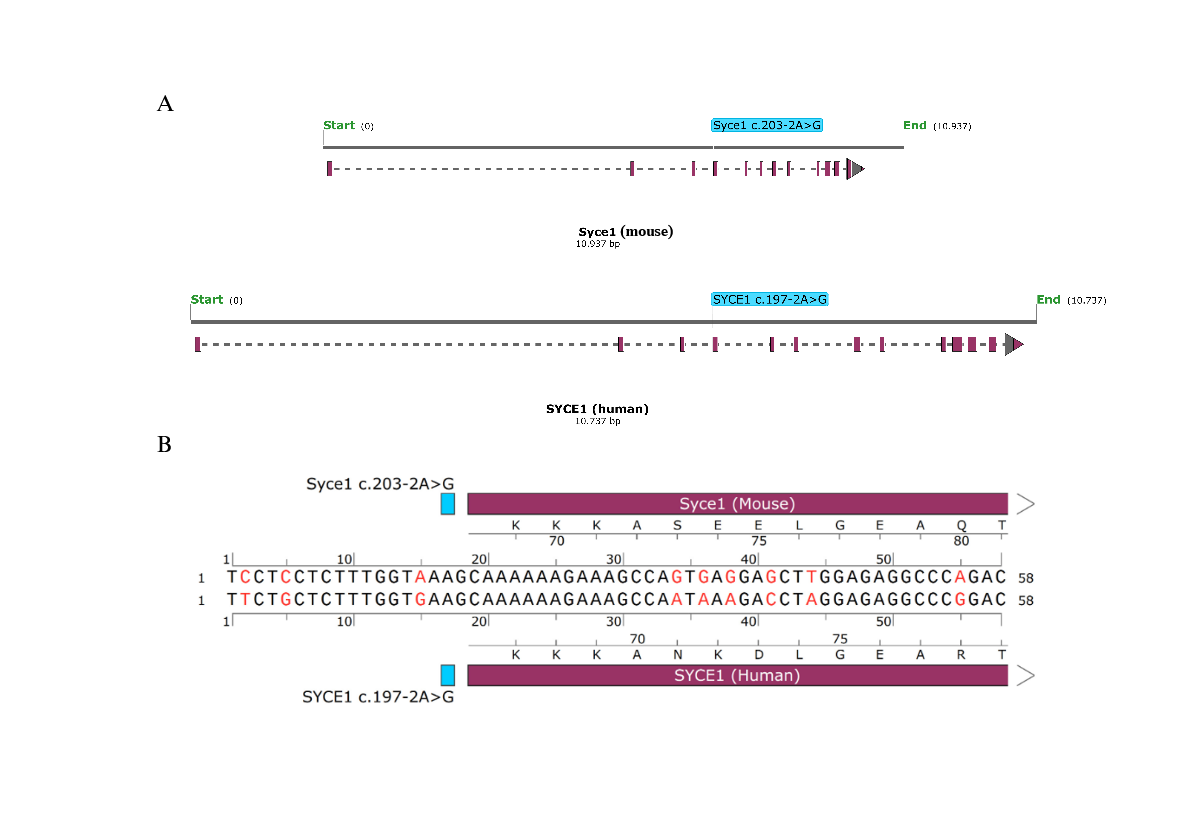
