## Supplementary material for "Genome editing efficiency in Spatula MVD-vitrified vs. fresh mouse zygotes: comparing microinjection and electroporation delivery": S2 Table. Target gene information and primer sequences

**S2 Table. ssODN sequence; target gene information and primer sequences.**

| **ssODN sequence** | | |
| --- | --- | --- |
| GGGCCCCCTCTAAGTTTTCTTTGGcGGGAGAGTGTGAAATCTCCTCATTTGTCCTTGAGGCTGTACTTACCAAATGTCTGTCCTCtTCTTTGGTAAgGCAAAAAAGAAAGCCAGTGAGGAGCTTGG | | |
| **Target gene** | **Primer name** | **Primer sequence** |
| *Syce1* | Fw Out Syce1 | ATCCCAGGTTAGACACACTCT |
| *Syce1* | Rv Out Syce1 | GCTGCTGGTGTGAGGCAATA |
| *Syce1* | Fw Syce1  (Sequencing primer) | AGCTTCCTTTTTGCTTTGCAG |
|  |  | **Guide sequence** |
|  |  | TCTTTTTTGCTTTACCAAAG |
