## Supplementary material for "Genome editing efficiency in Spatula MVD-vitrified vs. fresh mouse zygotes: comparing microinjection and electroporation delivery": S3 Table. Per-founder indel and knock-in scores obtained with the ICE (Inference of CRISPR Edits) Analysis Tool (EditCo Bio)

**S3 Table. Per-founder indel and knock-in scores obtained with the ICE (Inference of CRISPR Edits) Analysis Tool (EditCo Bio), and the resulting classification of each founder.**

| **Group** | **Pup ID** | **Indel score (%)** | **KI score (%)** | **Model fit (R²)** | **Indel-positive 0/1 *** | **KI-positive 0/1 *** |
| --- | --- | --- | --- | --- | --- | --- |
| F-MI | 0 | 81 | 0 | 0,92 | 1 | 0 |
|  | 1 | 29 | 0 | 0,29 | 0 | 0 |
|  | 2 | 99 | 0 | 0,99 | 1 | 0 |
|  | 3 | 73 | 0 | 0,87 | 1 | 0 |
|  | 14 | 65 | 19 | 0,95 | 1 | 1 |
|  | 15 | 54 | 26 | 0,94 | 1 | 1 |
|  | 16 | 0 | 0 | 1 | 0 | 0 |
|  | 17 | 84 | 0 | 0,92 | 1 | 0 |
|  | 29 | 3 | 0 | 0,03 | 0 | 0 |
|  | 54 | 0 | 0 | 1 | 0 | 0 |
|  | 55 | 0 | 0 | 1 | 0 | 0 |
|  | 56 | 41 | 0 | 0,41 | 0 | 0 |
|  | 57 | 51 | 0 | 0,51 | 0 | 0 |
|  | 58 | 0 | 0 | 1 | 0 | 0 |
|  | 59 | 0 | 0 | 1 | 0 | 0 |
|  | 64 | 0 | 0 | 1 | 0 | 0 |
|  | 65 | 0 | 0 | 1 | 0 | 0 |
|  | 66 | 0 | 0 | 1 | 0 | 0 |
|  | 67 | 0 | 0 | 1 | 0 | 0 |
|  | 68 | 0 | 0 | 1 | 0 | 0 |
|  | 69 | 0 | 0 | 1 | 0 | 0 |
|  | 70 | 0 | 0 | 1 | 0 | 0 |
|  | 71 | 0 | 0 | 1 | 0 | 0 |
|  | 72 | 36 | 0 | 0,56 | 0 | 0 |
| F-EP | 18 | 46 | 0 | 0,95 | 1 | 0 |
|  | 19 | 77 | 24 | 0,95 | 1 | 1 |
|  | 20 | 0 | 0 | 1 | 0 | 0 |
|  | 21 | 73 | 73 | 0,99 | 1 | 1 |
|  | 22 | 33 | 33 | 0,99 | 1 | 1 |
|  | 23 | 62 | 19 | 0,93 | 1 | 1 |
|  | 24 | 80 | 80 | 0,99 | 1 | 1 |
|  | 25 | 0 | 0 | 1 | 0 | 0 |
|  | 26 | 0 | 0 | 1 | 0 | 0 |
|  | 27 | 0 | 0 | 1 | 0 | 0 |
|  | 28 | 50 | 0 | 0,96 | 1 | 0 |
|  | 30 | 30 | 30 | 1 | 1 | 1 |
|  | 31 | 77 | 29 | 0,77 | 0 | 0 |
|  | 32 | 48 | 0 | 0,95 | 1 | 0 |
|  | 33 | 47 | 0 | 0,94 | 1 | 0 |
|  | 34 | 21 | 21 | 1 | 1 | 1 |
|  | 48 | 100 | 100 | 1 | 1 | 1 |
|  | 49 | 78 | 4 | 0,78 | 0 | 0 |
|  | 50 | 49 | 49 | 0,99 | 1 | 1 |
|  | 51 | 49 | 0 | 0,77 | 0 | 0 |
|  | 52 | 71 | 0 | 0,71 | 0 | 0 |
|  | 53 | 67 | 55 | 0,86 | 1 | 1 |
|  | 73 | 0 | 0 | 0,99 | 0 | 0 |
|  | 74 | 40 | 21 | 0,7 | 0 | 0 |
|  | 75 | 2 | 2 | 1 | 1 | 1 |
|  | 76 | 35 | 0 | 0,39 | 0 | 0 |
|  | 77 | 100 | 100 | 1 | 1 | 1 |
|  | 78 | 85 | 3 | 0,9 | 1 | 1 |
| V-MI | 4 | 70 | 2 | 0,7 | 0 | 0 |
|  | 5 | 61 | 19 | 0,94 | 1 | 1 |
|  | 6 | 4 | 0 | 0,04 | 0 | 0 |
|  | 7 | 0 | 0 | 0 | 0 | 0 |
|  | 13 | 76 | 76 | 1 | 1 | 1 |
|  | 41 | 19 | 19 | 1 | 1 | 1 |
|  | 42 | 79 | 0 | 0,94 | 1 | 0 |
|  | 43 | 26 | 26 | 0,99 | 1 | 1 |
|  | 44 | 95 | 0 | 0,95 | 1 | 0 |
|  | 45 | 89 | 89 | 1 | 1 | 1 |
|  | 46 | 65 | 39 | 0,98 | 1 | 1 |
|  | 47 | 49 | 49 | 0,99 | 1 | 1 |
| V-EP | 8 | 94 | 11 | 0,94 | 1 | 1 |
|  | 9 | 67 | 11 | 0,92 | 1 | 1 |
|  | 10 | 72 | 0 | 0,94 | 1 | 0 |
|  | 11 | 0 | 0 | 0 | 0 | 0 |
|  | 12 | 77 | 32 | 0,95 | 1 | 1 |
|  | 35 | 27 | 22 | 0,95 | 1 | 1 |
|  | 36 | 100 | 100 | 1 | 1 | 1 |
|  | 37 | 95 | 0 | 0,95 | 1 | 0 |
|  | 38 | 38 | 19 | 0,96 | 1 | 1 |
|  | 39 | 63 | 63 | 0,99 | 1 | 1 |
|  | 40 | 80 | 0 | 0,92 | 1 | 0 |
|  | 79 | 46 | 46 | 1 | 1 | 1 |
|  | 80 | 53 | 18 | 0,53 | 0 | 0 |
|  | 81 | 37 | 22 | 0,96 | 1 | 1 |
|  | 82 | 61 | 22 | 0,78 | 0 | 0 |
|  | 83 | 90 | 54 | 0,9 | 1 | 1 |

* A founder was classified as positive (1) when the corresponding score was ≥ 1% and the model fit (R²) was ≥ 0.8, and as non-positive (0) otherwise. This binary classification was the response variable in the statistical models. Seventeen founders returned a model fit below 0.8 and could not be resolved by Sanger deconvolution; these are classified as non-positive (see Genotyping of mice).
