## Supplementary material for "Genome editing efficiency in Spatula MVD-vitrified vs. fresh mouse zygotes: comparing microinjection and electroporation delivery": S4 Table. Type III analysis of variance for all response variables

| **Response variable** | **Experimental unit** | **N** | **Random effects** | **Den. DF** | **Delivery method (MI vs EP)** | | **Zygote status (fresh vs vitrified–warmed)** | | **Method × status** | |
| --- | --- | --- | --- | --- | --- | --- | --- | --- | --- | --- |
|  |  |  |  |  | **F** | **P** | **F** | **P** | **F** | **P** |
| **Embryo survival rate** | Treated zygote | 1693 | serie + Embryo | 1687 | **174,83** | **<0.0001** | 0,24 | 0,6208 | 1,80 | 0,1796 |
| **Cleavage rate** | Viable zygote | 1342 | serie + Embryo | 1336 | **13,14** | **0,0003** | 1,05 | 0,3059 | **8,10** | **0,0045** |
| **Pregnancy rate** | Recipient female | 36 | Serie + Female_ID | 30 | 0,62 | 0,4382 | 2,71 | 0,1103 | 0,62 | 0,4382 |
| **Birth rate** | Transferred embryo | 773 | Serie + Female_ID | 767 | 0,17 | 0,6780 | 2,30 | 0,1299 | 0,19 | 0,6593 |
| **Indel-positive founders** | Live-born pup | 80 | serie | 75 | 3,21 | 0,0771 | **5,60** | **0,0206** | 0,09 | 0,7610 |
| **Knock-in-positive founders** | Live-born pup | 80 | serie | 75 | **4,54** | **0,0363** | **8,84** | **0,0040** | **3,33** | **0,0719** |

Generalized linear mixed models (binomial), Navure v5.2.0. Fixed effects: delivery method, zygote status and their interaction. Random effects: serie = experimental replicate (one round comprising a session of each experimental group); Embryo = individual embryo; Female_ID = recipient female. Den. DF: Denominator degrees of freedom. Main effects were interpreted at P < 0.05. The interaction term was evaluated at P < 0.10 (see Statistical analysis).
