## Supplementary material for "Genome editing efficiency in Spatula MVD-vitrified vs. fresh mouse zygotes: comparing microinjection and electroporation delivery": S5 Table. Simple effects: comparison of the four experimental groups for the variables showing a significant interaction

| **Response variable** | **Experimental group** | **n** | **Estimated mean (%)** | **SE (%)** | **Tukey group** |
| --- | --- | --- | --- | --- | --- |
| **Cleavage rate — Group: F(3,1336) = 9.51, P < 0.0001** | | | | | |
|  | F-MI | 300 | 81 | 6 | **a** |
|  | F-EP | 414 | 63 | 9 | **b** |
|  | V-MI | 289 | 77 | 7 | **a** |
|  | V-EP | 339 | 75 | 7 | **a** |
| **Knock-in-positive founders — Group: F(3,75) = 3.86, P = 0.0126** | | | | | |
|  | F-MI | 24 | 8 | 6 | **b** |
|  | F-EP | 28 | 46 | 9 | **a** |
|  | V-MI | 12 | 58 | 14 | **a** |
|  | V-EP | 16 | 62 | 12 | **a** |

Tukey group: Groups sharing a letter do not differ significantly (P > 0.05). Letters correspond to the superscripts in Table 1. Values are model-estimated marginal means with their standard errors, and may therefore differ slightly from the raw proportions shown in Table 1.
